# Structural Vulnerability of the Mediator Complex Uncovered by Dominant-negative MED30 mutants

**DOI:** 10.64898/2026.12.12.773575

**Authors:** Chunyu Jin, Linjie Zhao, Yujia Liu, Jiani Wang, Wubin Ma, Likun Yao, Qiulian Wu, Jeremy N. Rich, Xi Fang, Michael G. Rosenfeld

## Abstract

The Mediator complex is an essential transcriptional coactivator that bridges sequence-specific transcription factors with RNA polymerase II. Although its architecture has been extensively characterized, the molecular mechanisms that maintain Mediator complex integrity remain poorly understood. Here, we systematically investigated the contribution of individual Mediator subunits to complex stability and identified MED30 as a central structural component required for maintaining Mediator integrity. Depletion of MED30 caused proteasome-dependent degradation of multiple Mediator subunits without altering their transcript abundance, resulting in reduced chromatin occupancy of Mediator across the genome while largely preserving active histone modifications. Comparative analyses revealed that only a subset of Mediator subunits, including MED30 and MED17, are broadly required for stabilizing the complex, consistent with their essential roles in cell viability. We further identified highly conserved residues within the coiled-coil domain whose mutation, particularly the D73A/R74A mutant, acts in a dominant-negative manner by incorporating into the Mediator complex and destabilizing endogenous subunit interactions. Expression of this mutant markedly impaired cancer cell growth and abolished the tumor-promoting activity of MED30 in xenograft models. Together, our findings identify MED30 as a structural hub that preserves Mediator complex integrity targeting MED30-dependent assembly may represent a therapeutic strategy for Mediator-dependent cancers.

## Main

The Mediator complex is an evolutionarily conserved multiprotein coactivator that plays a central role in RNA polymerase II (Pol II)-dependent transcription by bridging sequence-specific transcription factors with the basal transcription machinery^1–5^. In mammals, Mediator consists of 30 subunits organized into the Head, Middle, Tail, and kinase modules, enabling integration of diverse regulatory signals that control gene expression during development, differentiation, metabolism, and disease^1–6^. Recent cryo-electron microscopy (cryo-EM) studies have resolved the structures of the human Mediator complex and the Mediator–Pol II pre-initiation complex, providing unprecedented insights into its overall architecture and conformational dynamics^7–10^. Despite these structural advances, the molecular mechanisms that maintain the integrity and stability of the Mediator complex in living cells remain largely unknown.

The assembly and maintenance of large multiprotein complexes are essential for their biological functions. Although several Mediator subunits have been implicated in transcriptional regulation, increasing evidence suggests that they make unequal contributions to complex organization. MED14 serves as a central scaffold required for assembly of the core Mediator complex^11^, whereas MED1 and several Tail subunits primarily regulate context-dependent transcriptional programs^12–14^. In yeast, MED19 has been shown to stabilize interactions between Mediator modules^15^, and a genetic study demonstrated that MED30 is required for maintaining Mediator integrity during mouse cardiomyocyte development^16^. However, whether a structural hierarchy exists among Mediator subunits, how Mediator integrity is maintained, and which molecular interactions are essential for complex stability remain poorly understood.

Mediator-dependent transcription is frequently dysregulated in human cancer through aberrant activation of oncogenic transcription factors, particularly MYC^17^. Because Mediator functions primarily as a structural scaffold rather than an enzyme, it has remained a challenging therapeutic target. Identifying structural vulnerabilities that govern Mediator assembly may therefore provide an alternative strategy for disrupting oncogenic transcriptional programs. Whether such structural interactions are required for Mediator stability and can be exploited therapeutically has not been investigated.

Here, we systematically examined the contribution of individual Mediator subunits to complex stability and identified MED30 as a central structural hub required for maintaining Mediator integrity. We demonstrate that MED30 depletion induces proteasome-dependent degradation of multiple Mediator subunits without altering their transcript abundance, leading to a global reduction in Mediator chromatin occupancy while largely preserving active histone modifications. Structure-function analyses further reveal that the MED30 coiled-coil domain is indispensable for Mediator assembly and identify a conserved D73A/R74A mutation that acts as a dominant-negative mutant by disrupting endogenous Mediator interactions. Finally, we show that destabilization of MED30-mediated assembly suppresses tumor growth in vivo. Together, our findings uncover a previously unrecognized mechanism governing Mediator complex homeostasis and establish disruption of MED30-dependent assembly as a potential strategy for targeting Mediator-dependent cancers.

## Results

### Roles of MED30 in maintaining the integrity of the Mediator complex

To investigate the selective effect of the subunit in maintaining the integrity of Mediator complex, we performed shRNAs knockdown and Western blot profiling for multiple MED subunits in 293T cells. Three days after shRNAs infection, the protein levels for these subunits varied, in which MED30 or MED17 knockdown, the protein level of most of other components decreased (Fig. 1a,b and s1a). Notably, different subunits exhibited varying primary dependent subunits; for instance, MED18 was not or only minimally affected by MED17 or MED30, but was strongly affected by MED20, whereas MED20 exerted minimal effects on other components. MED22 knockdown primarily affected the levels of MED30 and MED23, but not other subunits (Fig. 1a,b and s1a). We confirmed the strong and weak influence to other subunits by repeating experiments in pancreatic cancer Mia PaCa-2 cells employing doxycycline (Dox)-inducible shRNA knockdown of MED30 or MED15. Consistent with the previous results, MED30 knockdown affected substantially other subunits, whereas MED15 knockdown affected none of the subunits examined (Fig. 1c). To investigate whether this represents an interaction-dependent protein stability control mechanism, we examined the mRNA level of Mediator subunit genes by RNA-seq with shMED30 knockdown, and found no significant alterations in mRNA levels for the regulated subunits (Fig. s1b). In contrast, treatment with the proteasome inhibitor MG-132 rescued the decreased Mediator component protein levels caused by MED30 depletion, whereas neither treatment with the transcription inhibitor actinomycin (ActD) nor the translation inhibitor cycloheximide (CHX) displayed similar effect (Fig. 1d). Together, these data indicate that the MED30 protects the stability of associated Mediator subunits from proteasome-dependent degradation. Previous studies utilizing CRISPR knockout approaches established that certain subunits of the Mediator complex are crucial for cell survival, while others are not [24]. Through our profiling, we observed that the subunits essential for stability correlated with those essential for cell viability. Therefore, we conclude that a subset of Mediator subunits is essential at least partially due to their role in regulating the complex stability at the protein level.

**Figure 1.**
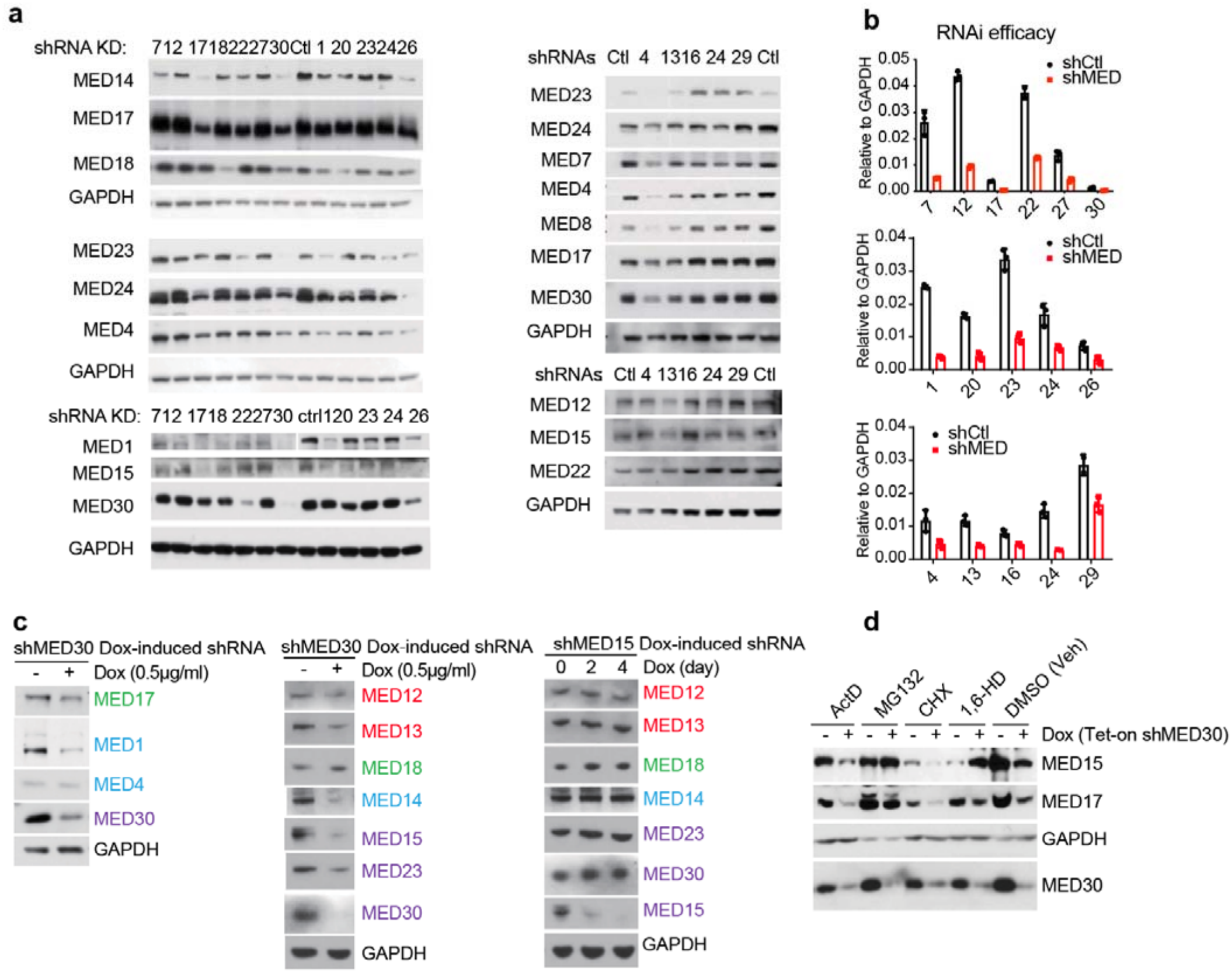
MED30 is one of the key components for Mediator stability. a. Left: Western blot for Mediator subunits under indicated shRNA knockdown condition (number represents Mediator subunit number). b. RT-qPCR to detect the knockdown efficacy. T-test p<0.05 for all. c. Western blot to detect the effect of doxycycline(dox)-induced shMED30 knockdown for 3 days, or shMED15 knockdown for 2 or 4 days on other components of MED in Mia PaCa-2 cells. d. Western blot to detect the Mediator components in indicated treatment conditions: actinomycin D (ActD): 10mg/ml; MG-132:10ug/ml cycloheximide (CHX): 10mg/ml, 1,6HD: 2%, DMSO: 0.1% overnight (~8h) in Dox-induced MED30 overexpression for 2 days in Mia PaCa-2 cells.

To investigate whether the influence on other subunits’ total protein level affects the amount in the complex, we performed co-IP (immunoprecipitation) MED1, MED 17, or MED30 under the condition of knockdown of MED17, MED4, and MED30, respectively, and observed that decreased total protein level indeed correlated with the level of interaction (Fig. s1c). To assess the requirement of MED30 in maintaining the Mediator complex level in the genome, we performed CUT&Tag for MED1, MED 17, and MED 23, with or without *MED30* knockdown in Mia PaCa-2 cells. Peak density heatmap analysis showed that the binding density of all these subunits decreased upon *MED30* knockdown (Fig. 2a and s2a). We also verified this result by MED30 and MED17 ChIP-seq with or without MED30 knockdown in two replicates (Fig. 2b). Genome browser snapshot confirmed the decrease in both strong binding sites in histone gene cluster regions and weak binding sites across the genome (Fig. s2b). In contrast, the histone marks H3K27Ac and H3K4me3 were unaltered (Fig. 2c), demonstrating that acute MED30 depletion specifically affect the amount of Mediator components on chromatin rather than epigenetic marks.

**Figure 2.**
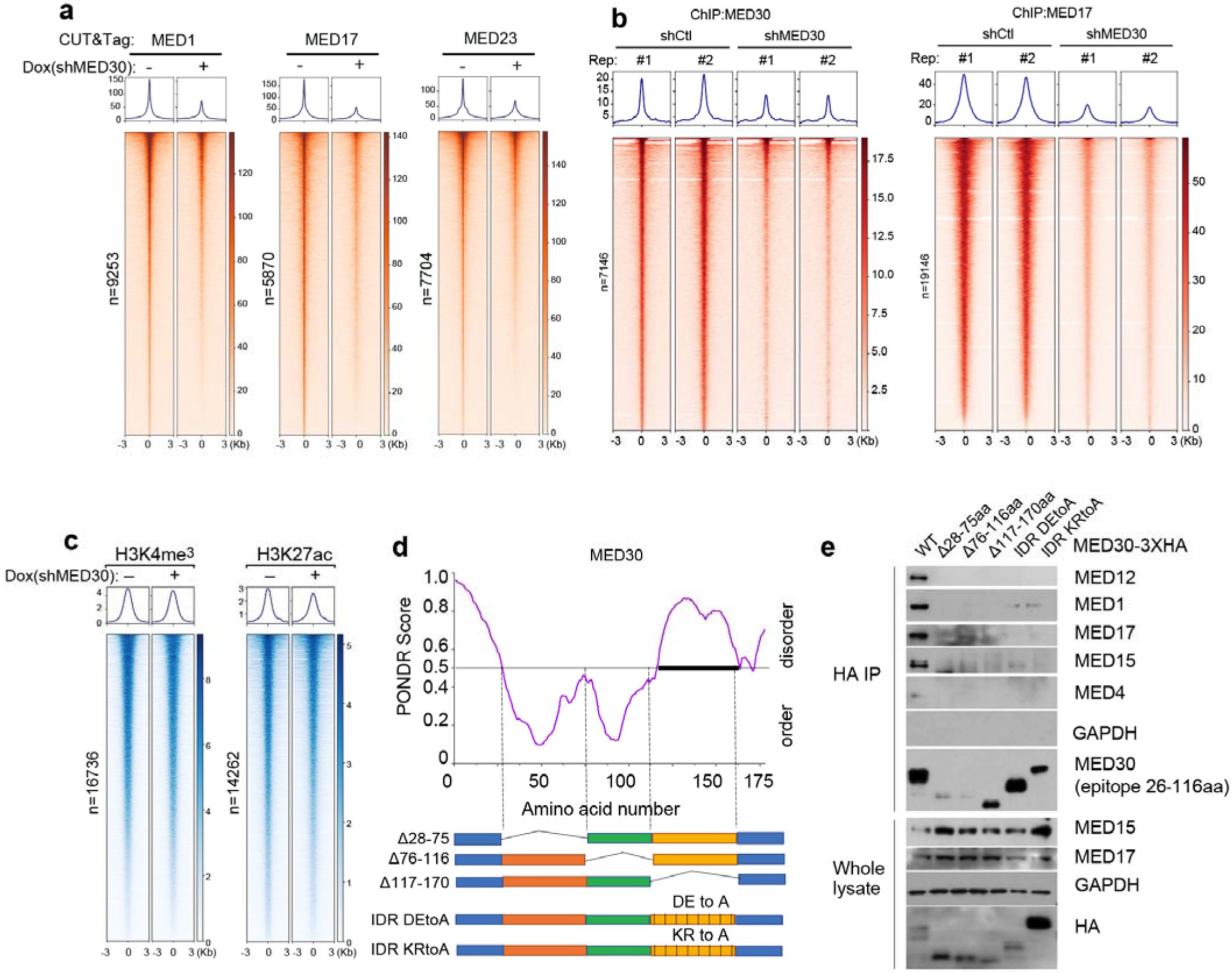
knockdown of MED30 leads to less Mediator’s binding on genome. a. Cut&Tag heatmap of indicated factor in Dox-inducible shMED30 Mia PaCa-2 cells. Experiments were done in 0.5ug/ml Dox treated for 3 days condition. b. Tag density heatmap to measure shMED30 effect on MED30 or MED17 binding, centered on shCtl (shControl, non-target shRNA) peaks for each factor. c. H3K27Ac and H3K4me3 Cut&Tag heatmap of indicated factor in Dox-inducible shMED30 Mia PaCa-2 cells, conditions as (a). d. Schematic diagram of MED30 protein feature and plasmid constructs used for each region’s analysis. e. Co-IP of HA-tagged MED30 full length or fragments with other Mediator components in Dox-induced plasmid expression system in Mia PaCa-2 cells.

PONDR score revealed it contained N-terminal ordered region and C-terminal disordered region (Fig. 2d). To elucidate each region’s function, we constructed HA-tagged deletion fragments of MED30: Δ28-75 (ordered), Δ76-116 (ordered) and Δ117-170 (disordered) and the mutants of IDR domain charged to uncharged amino acid changes: aspartic acid/glutamic acid to alanine (DE to A) and lysine/arginine to alanine (KR to A) (Fig. 2d) for interaction testing. Co-IP of these variants to other Mediator subunits showed that the interactions were diminished or dramatically decreased (Fig. 2e). These results promote us to investigate the exact mechanism and how to utilize it to regulate biological process such as cell growth.

### Specific point mutations in the coiled-coil domain of MED30 exhibit a functional dominant negative effect

We noted that the interactions between MED30 and other components in IDR region KR to A and DE to A mutations were not as completely abolished as the coiled-coil deletions, suggesting the coiled-coil region is more critical for maintaining MED30 structure. Indeed, we observed that the amino acid sequence in IDR is less conserved than that of the coiled-coil region among 400 species (Fig. s3a). To screen which amino acid is critical for MED30 function, we mutated the high-conserved amino acid in expression plasmids, and introduced each mutation into cells. After verifying that these point mutations were all able to stably express, as tested in 293T cells (Fig. s3b), they were integrated into Mia PaCa2 cells under Tet-on system to test whether expression of any of these mutations affected cell growth. Gradient concentrations of doxycycline were added into culture medium to induce the exogenous mutants or WT MED30 expression, in presence of endogenous WT MED30. As a result, the presence of many of these mutations strongly affected cell growth or survival, in which D73A&R74A (73/74A) and P61W have the strongest influence (Fig. 3a). We speculated that the mutated forms were able to integrate into the Mediator complex, but destabilize the complex. To test this idea, we performed a series of co-IP experiments to detect the subunit interaction changes with the presence of the point mutants. The interaction of exogenously expressed MED30 with other components, for example MED15, was significantly decreased in mutants compared to WT, with the strongest effect in 73/74A mutant (Fig. 3b). The interpretation would be either MED30 73/74A mutant can not integrate into Mediator complex, or it can transient integrated into the complex but destabilize the complex. The difference between the two possibilities is whether it affects the endogenous subunit-subunit interaction. To examine this, we then performed co-IP to test the interaction level of the overall MED30 and MED17 with or without exogenous WT or 73/74A MED30 (no HA tag), and observed that overall MED30 and MED17 interaction was indeed dramatically decreased with exogenous expressed 73/74A mutant compared to WT (Fig. 3c). This result indicated 73/74A mutant also affect endogenous WT MED30 interacting with other subunits, supporting the hypothesis that mutated MED30 was able to integrate into the complex but destabilized it. Moreover, we compared other subunit-subunit interaction levels with or without additional 73/74A expression, and found that with 73/74A expression, the interaction of MED30 with MED17 and MED4 was substantially affected, but the interactions among MED1 (Middle) and MED17 (Head), MED1 (Middle) and MED4 (Middle) did not seem to be affected (Fig. 3d), suggesting that the Mediator complex was losing part of its components with additional 73/74A expression. Cryo-EM structure from the Protein Data Bank (PDB) indicates that 74R is likely to form a hydrogen bond with 58M, located on another helix, to stabilize the two-helix structure (Fig. 3e).Together, these data indicate that the 73/74A-mutated MED30 dramatically decreases the functional portion of MED30, possibly by competing with wild-type MED30 for Mediator formation and then destabilizing at least part of the complex.

**Figure 3.**
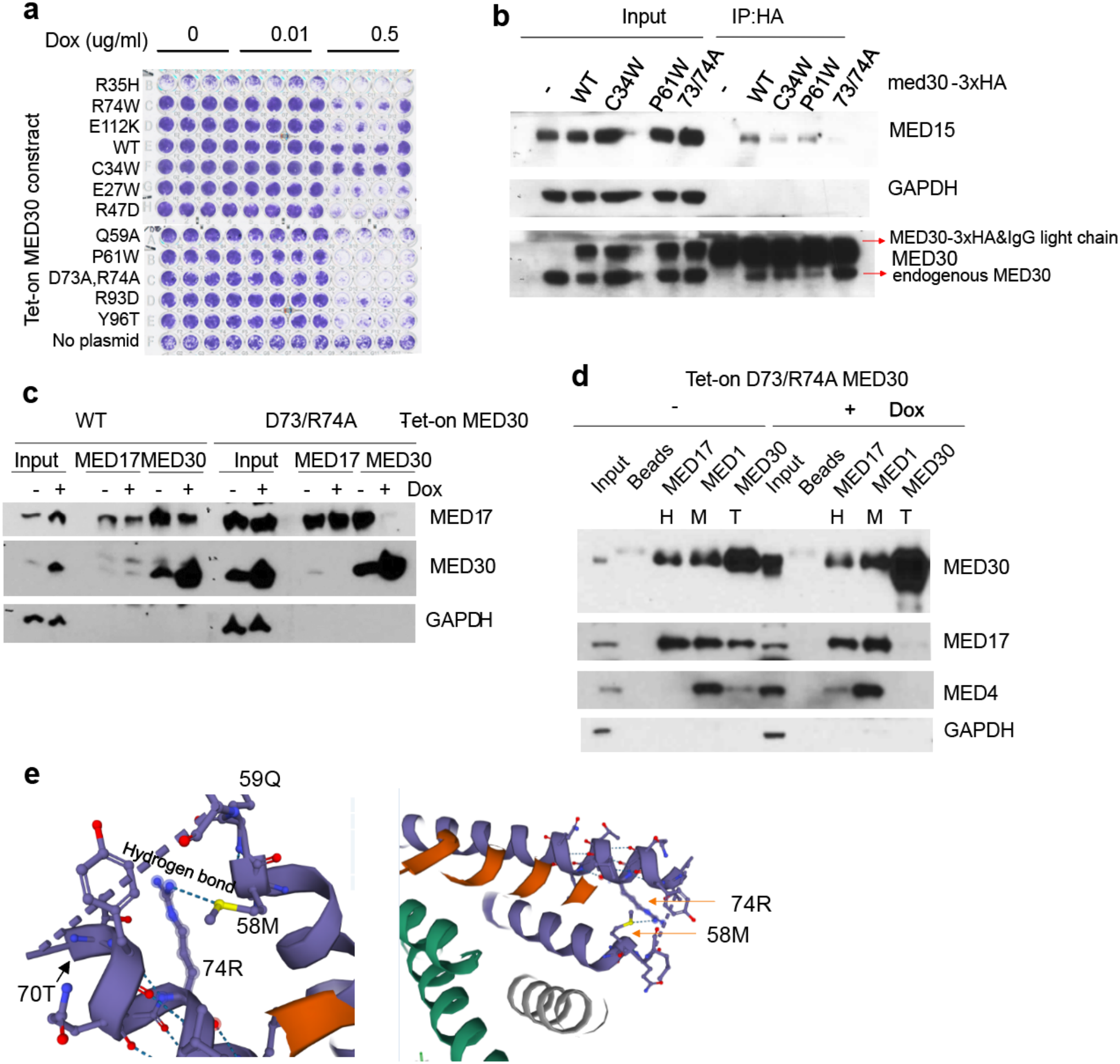
MED30 D73A/R74A is a functional dominant negative mutant. a. Crystal violet staining to show the cells in cell growth assay for the indicated MED30 mutant expression in presence of WT MED30 in Mia PaCa-2 cells. b. IP-western blot to show the interaction of indicated proteins with the exogenous expression of WT or mutated MED30 in Mia PaCa-2 cells. c. IP-western blot to show the interaction of indicated proteins with or without exogenous expression of WT or 73/74A MED30 in Mia PaCa-2 cells. 0.5ug/ml doxycycline was added into medium 2 days before assay. d. IP-western blot to show the interaction of indicated proteins with or without exogenous expression 73/74A MED30 in Mia PaCa-2 cells. 0.5ug/ml doxycycline was added into medium 2 days before assay. e. MED30 protein secondary structure view from Protein Data Bank (PDB) https://www.rcsb.org/3d-view/7ENA

### MED30 overexpression promote tumor growth but not 73/74A mutation

Finally, we investigated whether the identified MED30 dominant-negative form exhibits biological significance in tumor growth in animals. While wild type MED30 overexpression accelerated tumor growth, with MED30 73/74A Mia PaCa-2 cells xenograft in nude mice, 73/74A expression dramatically inhibited tumor growth (Fig. 4a), similar to the effects of MED30 knockdown, which repressed tumor growth in vivo (Figs 6b-d, and s4a).

**Figure 4.**
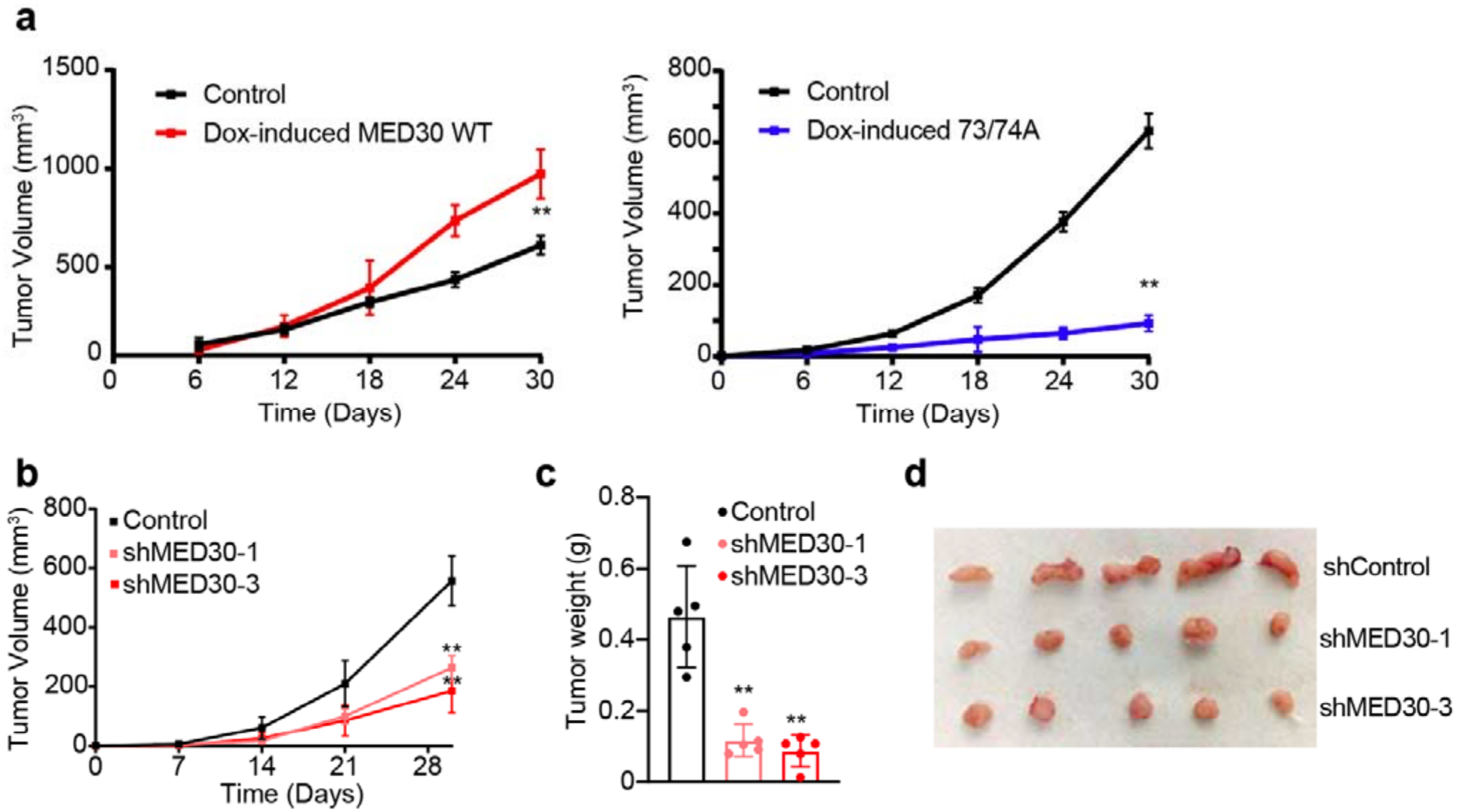
Transcriptome and *in vivo* test for MED30 73/74A mutant. a. Mouse xenograft tumor growth curve for dox-induced MED30 73/74A expression in Mia PaCa-2 cells mouse xenograft (n=5 for each group, **P< 0.01 log-rank test). b. Tumor growth volume, (c) final weight and (d) image of Mia PaCa-2 xenograft with or without shMED30 knockdown, in nude mice (n=5 for each group. For growth curve, *P < 0.05, **P< 0.01 log-rank test. For weight, *P < 0.05**P < 0.01, two-tailed Student’s t test).

## Discussion

Assembly of multisubunit protein complexes is tightly coupled to cellular protein quality-control systems. Increasing evidence indicates that subunits failing to assemble into their native complexes are recognized as “orphan” proteins and rapidly eliminated by the ubiquitin–proteasome system, thereby preventing accumulation of unstable or potentially toxic intermediates ^18–20^. This assembly-coupled degradation mechanism has been described for numerous macromolecular complexes, including the ribosome, proteasome, nuclear pore complex, and chromatin-remodeling complexes, highlighting protein homeostasis as a fundamental principle governing the maintenance of large molecular assemblies ^19–22^. Our findings suggest that the Mediator complex is regulated through a similar mechanism. MED30 depletion resulted in coordinated loss of multiple Mediator proteins without significant changes in their transcript abundance, whereas proteasome inhibition largely rescued their protein levels. These observations indicate that destabilization of the Mediator complex primarily occurs at the post-translational level and is consistent with a model in which disruption of MED30 generates unassembled Mediator subunits that become substrates for proteasome-dependent degradation. Although the ubiquitin ligases responsible for this process remain unknown, our data suggest that maintenance of Mediator integrity depends not only on proper assembly but also on continuous surveillance by cellular protein quality-control pathways.

A major mechanistic finding of this study is the identification of the MED30 coiled-coil domain as a critical structural element required for Mediator assembly. Coiled-coil motifs are widely used to organize large macromolecular complexes because they provide highly specific yet reversible protein-protein interactions through conserved heptad-repeat architecture^23^. Rather than serving merely as structural spacers, coiled-coil interfaces frequently determine the stability, assembly pathway, and dynamic remodeling of multiprotein complexes^23–25^. Our mutational analyses demonstrate that the highly conserved D73A/R74A mutation functions as a dominant-negative allele that destabilizes endogenous Mediator assembly. Unlike MED30 depletion, which removes an essential structural component from the complex, the mutant protein remains expressed and retains the ability to associate with Mediator but markedly weakens interactions among endogenous subunits. These observations support a model in which the mutant is incorporated into assembling Mediator complexes but disrupts productive intermolecular contacts, thereby reducing the fraction of fully functional Mediator complexes. Similar dominant-negative mechanisms have been described for numerous structural proteins in which mutant subunits poison higher-order assembly by competing with their wild-type counterparts ^26–28^. Our data suggest that the Mediator complex is similarly vulnerable to perturbation of a single critical structural interface.

An increasing number of proteins have been discovered to possess Intrinsically Disordered Regions (IDRs) and to exhibit potential phase separation properties. However, the manipulation of IDRs, which are typically large regions, is challenging. This study highlights the importance of the coiled-coil domain adjacent to the IDR in maintaining the MED30 function of phase-separated particles. Coiled-coil proteins are characterized by a highly recognizable heptad repeat sequence, denoted “abcdefg”, with hydrophobic residues typically occupying positions “a” and “d”, and charged residues occupying positions “e” and “g”, forming an intermolecular salt bridge^23^. The loss of function resulting from the 73/74A mutation is likely due to the disruption of the hydrogen bond with 58M at a typical heptad repeat site where R74 is in the “g” position, then stabilizing the two helixes (Fig. s4b). Interestingly, analogous mechanisms have been reported in several phase-separated regulatory assemblies, where disruption of short structural motifs adjacent to intrinsically disordered regions selectively impairs condensate formation while preserving protein abundance ^29,30^. These observations suggest that stable structural motifs and intrinsically disordered regions cooperate to maintain the architecture of large regulatory assemblies. Unlike conventional approaches that inhibit catalytic activity, perturbation of a single structural interface was sufficient to destabilize Mediator assembly and suppress tumor growth. This proof-of-principle suggests that targeting critical protein-protein interactions may represent an alternative strategy for modulating Mediator-dependent transcription and provides a framework for developing therapeutic approaches against non-enzymatic transcriptional regulators.

### Limitation of this study

Although our biochemical and mutational analyses demonstrate that the coiled-coil domain of MED30 is critical for Mediator complex stability, the structural basis of how the identified mutations destabilize the intact complex awaits high-resolution structural characterization. While the dominant-negative MED30 mutant effectively suppressed tumor growth in xenograft models, its therapeutic feasibility, specificity, and potential effects on normal tissues require further investigation. Addressing these questions will further refine our understanding of Mediator assembly and facilitate the development of strategies targeting Mediator integrity in cancer.

## Data availability

The raw reads and processed data for high-throughput sequencing generated in this study have been deposited in the Gene Expression Omnibus (GEO) with accession number GSE249179.

## LEAD CONTACT AND MATERIALS AVAILABILITY

Further information and requests for resources and reagents should be directed to and will be fulfilled by the lead contact, Michael G. Rosenfeld

## EXPERIMENTAL MODEL AND SUBJECT DETAILS

### Human cell lines and culture

Mia PaCa-2, HEK293T cells were obtained from ATCC were cultured in DMEM (GIBCO_#10566) media supplemented with 10% FBS. Cell lines were maintained using standard tissue culture techniques. All cells were cultured in a 5% CO2 humidified incubator at 37 °C. Mycoplasma negativity was ensured routinely.

### Animal models

NSG (NOD.Cg-Prkdcscid Il2rgtm1Wjl/SzJ) mice were purchased from the Jackson Laboratory, Bar Harbor, ME, USA. All animal experiments were approved by the Institutional Animal Care and Use Committee of UCSD.

## METHOD DETAILS

### Construct, Lentivirus Packaging, and Stable cell line generation

pLKO lentiviral shRNA constructs and control shRNA constructs were purchased from Sigma. Tet-on shRNA constructs were homemade by annealing the shRNA sequence to pLKO.1 vector (addgene#326721). Knockdown experiments with lentivirus shRNAs were conducted according to the standard lentivirus package and transduction protocols from Addgene or Sigma. For cDNA overexpression experiments, cDNA was cloned into pTEPRT vector. This vector is doxycycline-inducible all-in-one construct with improved tetracycline controlled transactivator (TetR) and target gene expression driven by tandem Tet operators. The constructs carry puromycin resistant gene for positive selection. For the induction of target gene expression, titrated doxycycline was supplemented into the culture medium to achieve an expression of near endogenous level. pLKO-based lentiviral shRNA plasmids were co-transfected with packaging plasmids (psPAX2 and pMD2.G) into 293T cells.

Lentiviruses were harvested, concentrated, and used for cell infection. Stable knockdown Mia PaCa-2 cells were selected with 0.4 mg/ml puromycin and collected for experiments within 5 days. For doxycycline induced knockdown or overexpression, the concentration of doxycycline was 0.5ug/ml unless specified.

### qPCR, Data Analysis, and Statistical Analysis

For qRT-PCR experiments, the Mia PaCa-2 or glioblastoma cells with indicated shRNA knockdown or gene over expression were collected RNA was isolated using RNA extraction kit (Zymo Research) or RNeasy column (QIAGEN). Total RNA then was reverse-transcribed using SuperScript III Reverse Transcriptase (Life Technologies) or following manufacturer’s instructions. qPCRs were performed in MX3000P (Stratagene) using 2X qPCR master mix from Affymetrix or Bio-Rad. Relative quantities (RQ) of gene expression levels were normalized to GAPDH unless specified. A list of primers used for qPCR is provided (Key Resources Table).

For all qRT-PCRs, experiments were performed with at least three independent biological replicates and three technical replicates for each reaction. Results are reported as mean ± SD of a representative batch Data were analyzed and statistics were performed using unpaired two-tailed Student’s t tests. Significant differences between two groups were noted by asterisks (* p < 0.05, ** p < 0.01, *** p < 0.001).

### Western blot and immunoprecipitation

Immunoblot was performed per a general western-blot protocol (Abcam). Primary antibodies were listed in Key Resources Table.

For immunoprecipitations, cells were rinsed with ice-cold PBS and then lysed in mild lysis buffer (150 mM NaCl, 20 mM Tris-Cl pH7.4, 0.5% Triton X-100) with protease inhibitors (Roche, #11873580001), rotating at 4°C for 30 minutes and centrifuged at 12,000 rpm for 10 minutes. Primary antibodies were added into the supernatant cell lysate and incubated overnight 4°C with rotation. Then 20ul (for 2ug antibody) Protein A/G magnetic beads (Pierce, #88803) were added and incubated with rotation for 3 hours at 4 °C. Immunoprecipitants were washed four times with lysis buffer and were denatured by SDS-PAGE sample buffer and boiled for 5 minutes. Sample were followed by immunoblot analysis with antibodies indicated in the figures.

### Transcription/translation/proteasome inhibitor treatment

Teton Dox-induced MED30 overexpression stable Mia PaCa-2 cells were seeded into 12-well plate and added or did not add 0.5ug/ml doxycycline for 2 days before treating with indicated inhibitors. Transcription inhibitor actinomycin D (ActD) dissolved in DMSO to a concentration of 10mg/ml, translation inhibitor cycloheximide (CHX) dissolved in DMSO to a concentration of 10mg/ml, proteasome inhibitor MG-132 dissolved in DMSO to a concentration of 10mg/ml, and DMSO (vehicle control) were added to medium at 1:1000, and 1,6-HD dissolved in water was added to medium at final concentration of 2%. Cells were incubated for 8h before subjected to western blot.

### Cell proliferation assays

Proliferation assay for Mia PaCa-2 cells was performed in two ways: one is violet staining; the other is measured by MTT (Sigma) reagent. 3000-6000 cells per well with indicated treatment were seeded in 96-well plate with 6 replicates. Violet staining: At the day of assay, cells were rinsed by PBS and fixed by 4% paraformaldehyde for 15min at room temperature before staining with 0.1% crystal violet (Sigma-Aldrich) (dissolved in 2% ethanol) for 20min at room temperature. Then cells were washed by water for 3 times followed by imaging. MTT assay: MTT was dissolved in PBS at 5mg/ml (10X working solution) and added 10ul to 100ul culture medium and incubated for 3h in the cell culture incubator. After incubation, supernatant was discarded and the plate was scanned for taking picture. Then use 100ul DMSO to dissolve the dark blue product generated in the cell, and 540nm absorbance was measured after a few minutes’ shaking.

### Chromatin immunoprecipitation and sequencing (ChIP-seq) and analysis

ChIP-seq were performed in Mia PaCa-2 cells with antibodies MED17 (Invitrogen PA530314) and MED30 (from Dr. Thomas G. Boyer, UT health San Antonio, homemade) respectively. ChIP-seq was perform with or without three days 0.5ug/ml Dox treatment in Dox-induced shMED30 Mia PaCa-2 cells. 1-5 million cells were dual cross-linked with 2 mM disuccinimidyl glutarate (DSG, ProteoChem, #C11041GM) for 20min at room temperature and followed by 1% formaldehyde for 10 min for Mediator’s ChIP. For transcription factors’ ChIP, cells were only fixed in 1% formaldehyde for 10 min. In both situations, the cross-linking was quenched with 0.125M glycine for 5 min. Chromatin was fragmented using a Bioruptor to get 200-500bp fragments. Subsequently, the soluble chromatin was incubated with 1-3 mg antibodies at 4°C overnight. Immunoprecipitated complexes were collected using 20ul Protein G Dynabeads (Life Technologies) per reaction. After washing, the protein-DNA complexes were eluted and de-crosslinked overnight at 65°C. and DNA was purified with QIAquick PCR Purification Kit (Qiagen, # 28104). The ChIP-seq DNA library construction was performed using Illumina’s ChIP-seq Sample prep kit or ABclonal’s the Rapid DNA Lib Prep Kit (ABclonal, #RK20200). Library was usually amplified by 14 cycles of qPCR. Constructed libraries were further double size selected between 150-600 bp with AMPure XP (Beckman, #A63881) and sequenced on NovaSeq 6000 with 100 bp paired-end reads at the UCSD IGM Genomics Center. The sequence tag returned by the Illumina Pipeline was adapter trimmed by Trim Galore and aligned to the hg38 assembly by Bowtie2. For subsequent visualization of ChIP-Seq signal, bigwig files were generated using the

DeepTools “bamCoverage” script integrated in Galaxy server using “Normalized to reads per kilobase per million(RPKM)”. DeepTools “computeMatrix”, “plotHeatmap”, and “plotProfile” functions were used to generate heatmaps and profile plots. The data were visualized by preparing custom tracks on the University of California, Santa Cruz (UCSC) genome browser. Peaks were identified by MACS2. For the replicated samples, peaks were called by “pool” mode. Peak file was uploaded to UCSC genome browser aligned with BamCoverage (bigwig) to check the reliability of peak calling.

### CUT&Tag-seq and analysis

Bench top CUT&Tag version 3 was performed as previously described ^31^, with modifications. Specifically, cells were seeded in 24-well plate at 30-50% confluency, and treated with indicated doxycycline concentration for two days to allow the induction of shRNAs, and the attachment to the well’s bottom. On the day of experiment, cells in culture media were lightly fixed (0.1 % formaldehyde for 2 minutes) for non-histone epitopes or without fixation for histone marks, and quenched glycine of >twice molar concentration of formaldehyde. Next, the cells were washed with PEX buffer (PBS, 2mM EDTA, 0.1% Triton X-100) for 5min thrice, in order to complete remove Mg2+ and permeabilize the cell. Then the cells were blocked by antibody buffer (0.1%BSA, 2mMEDTA) for 10-30min at room temperature, and subjected to primary antibody incubation overnight at 4°C. The antibodies were used as 1:1000 dilution in antibody buffer if not specified. The next day the primary antibody was removed and wash with wash buffer (20mMTrisCl pH7.4, 150mMNaCl, 0.05%Triton X-100) for 5min, and then incubated with secondary antibody 1:2000 diluted in wash buffer for 1h. The secondary antibody contains fluorophore (Alexa Fluor^TM^) so the signal can be checked under microscope. After secondary antibody incubation, cells were washed three times with wash buffer, and then add adapter loaded pAG-Tn5 (purified in-house ^32^) in Dig300 buffer (20mMTrisCl pH7.4, 300mMNaCl, 0.05%Triton X-100) for 1h, followed by three time wash in Dig-300 buffer. Then cells were subjected to tagmentation buffer (10mMMgCl_2_ in Dig-300 buffer) at 37°C for 1-3h, and terminated and de-crosslinked by adding 7.5ul 0.5MEDTA, 8ul 10%SDS, 0.25ul 20mg/ml proteinase K per 150ul tagmentation buffer in one well and incubated at 65 °C for 30 min, and transferred into Eppendorf tube to avoid evaporation and continue de-crosslinking overnight, followed by DNA purification with DNA purification Kit (Qiagen). The DNA was eluted and utilized as template for PCR reaction with i7 and i5 dual-index for library construction and sequenced on the NovaSeq 6000 with 100 bp paired-end reads at the UCSD IGM Genomics Center. Because the sequencing is deep, the signal is not sparse. The data analysis procedures were similar with in ChIP-seq above. Peaks were called by MACS2 with default parameter.

### Tumor xenograft models

For Mia PaCa-2 MED30 mutant overexpression xenograft, doxycycline-induced MED30 construct was integrated into Mia PaCa-2 cells to establish stable cell line. Then 6-8 weeks old NSG mice (NOD.Cg-Prkdcscid Il2rgtm1Wjl/SzJ, The Jackson Laboratory, Bar Harbor, ME, USA) were implanted with 10^6 cells by subcutaneous injection, and random divide into Dox and non-Dox group (n=5 each). Dox group was supplied with 1mg/ml doxycycline in drinking water in three days post injection. For Mia PaCa-2 shMED30 knockdown xenograft, cells were infected with lentivirus shControl or two shMED30 respectively two days before injection. Tumor dimensions were measured once when tumours were palpable. Tumour volumes were monitored twice a week till calculated using the equation (length2 × width)/2. Both male and female mice were used in studies. All animal procedures were approved and conducted in accordance with the guidelines provided by the institutional animal care and use committee (IACUC) at University of California San Diego. Group size for in vivo experiments were selected empirically based on prior knowledge of the intragroup variation of tumor growth, in which 5-10 mice/treatment are commonly used in similar studies. Samples/animals are randomly allocated to groups. No data were excluded from analysis. To ensure the results were draw blindly, the injection and measurement were done by the staff that do not have knowledge of expected results.

## AUTHOR CONTRIBUTIONS

C.J., X.F., J.N.R., and M.G.R. conceived the study and designed the experiments with input from all authors. C.J. performed most molecular and cellular experiments with technical support from Y.L, J.W., W.M., and L.Y.. L.Z. performed *in vivo* studies in with assistance from Q.W.. C.J. performed bioinformatics analyses. C.J. and M.G.R. drafted manuscript, with input from all authors.

## ACKNOWLEDGMENTS

This work is supported by NIH grants (DK018477, DK039949, and HL150521) to M.G.R., by NIH grants (NS103434, CA197718, CA238662, and CA268634) to J.N.R., NIH K99/R00HL143210 to X.F., and by NIH/NCI K22 Award (K22CA255404) to C.J. This publication includes data generated at the UC San Diego IGM Genomics Center utilizing an Illumina NovaSeq 6000 that was purchased with funding from a National Institutes of Health SIG grant (#S10 OD026929). We thank Dr. Thomas G. Boyer, (University of Texas Health Science Center at San Antonio) for MED30 and MED4 antibodies and Janet Hightower for assistant with figure preparation.

---

**Figure S1.**
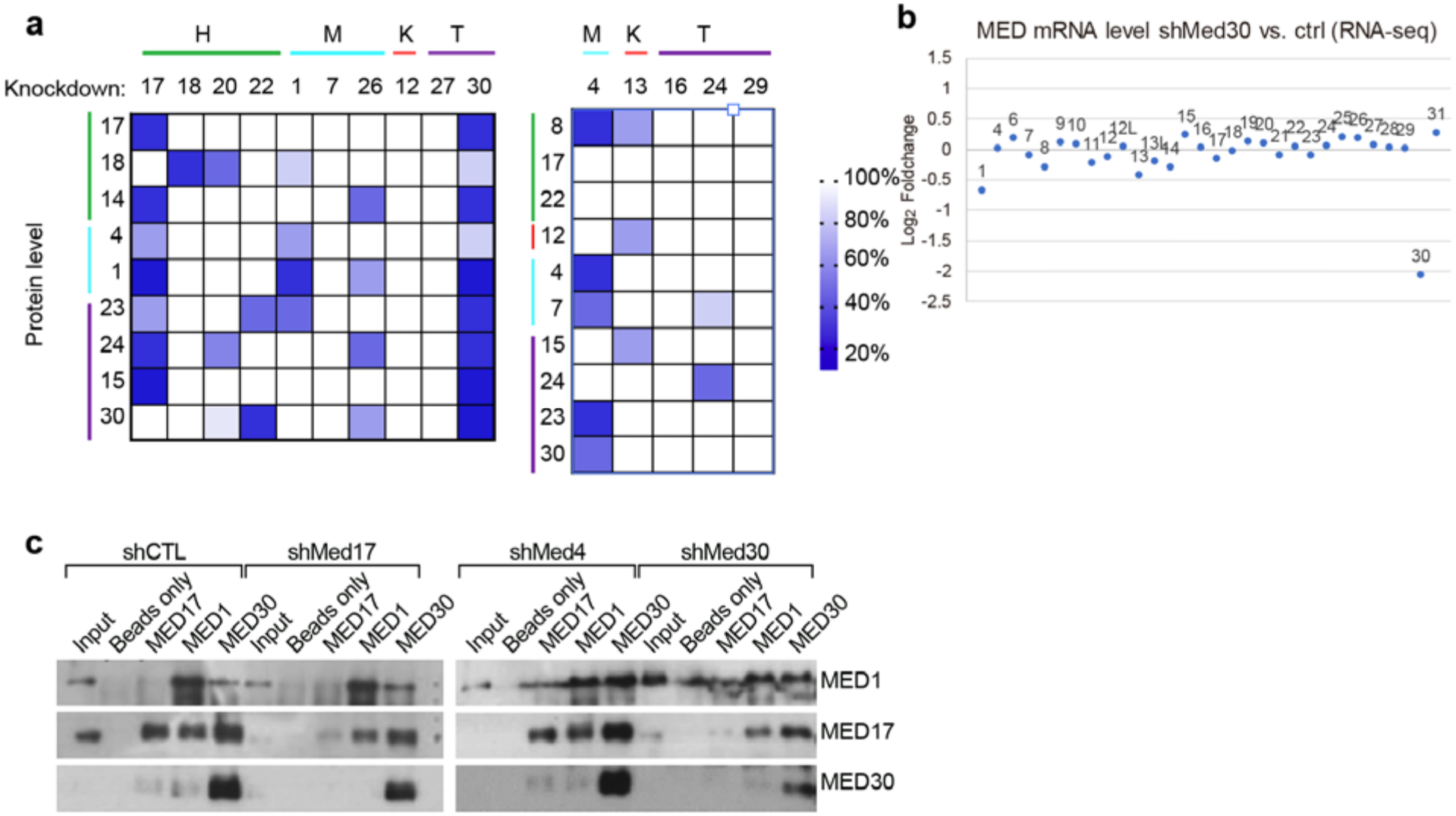
Interdependency for Mediator subunits. a. Heatmap summarizing the western blot results (in main figure) for Mediator subunits level with indicated knockdown. b. RNA-seq log2FC of Mediator component genes in Dox-inducible shMED30 (+/-Dox) Mia PaCa-2 cells. The numbers represent Mediator component number. c. Co-IP of indicated Mediator subunits in shRNAs knockdown condition in Mia PaCa-2 cells.

**Figure S2.**
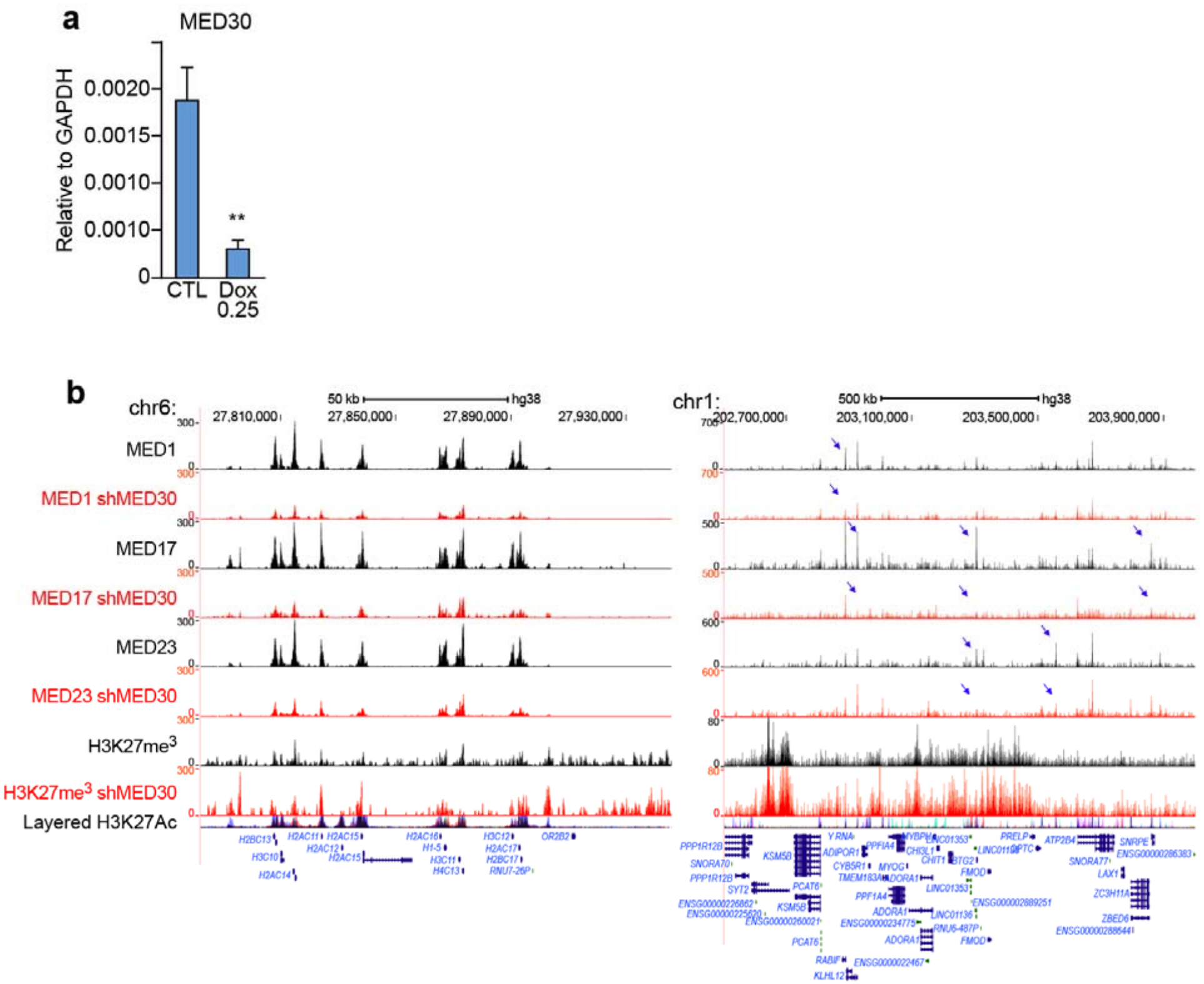
MED30 is required for the amount of other Mediator subunits in the complex. a. RT-qPCR to detect knockdown efficacy for CUT&Tag experiment in Tet-on shMED30 Mia PaCa-2 cells with or without 2 days 0.25ug/ml dox induction (primer: MED30-3). **p<0.01, two-tailed Student’s t-test. b. Genome browser snapshot example of MED30 knockdown MED1,17,23 and H3K27me3 CUT&Tag.

**Figure S3.**
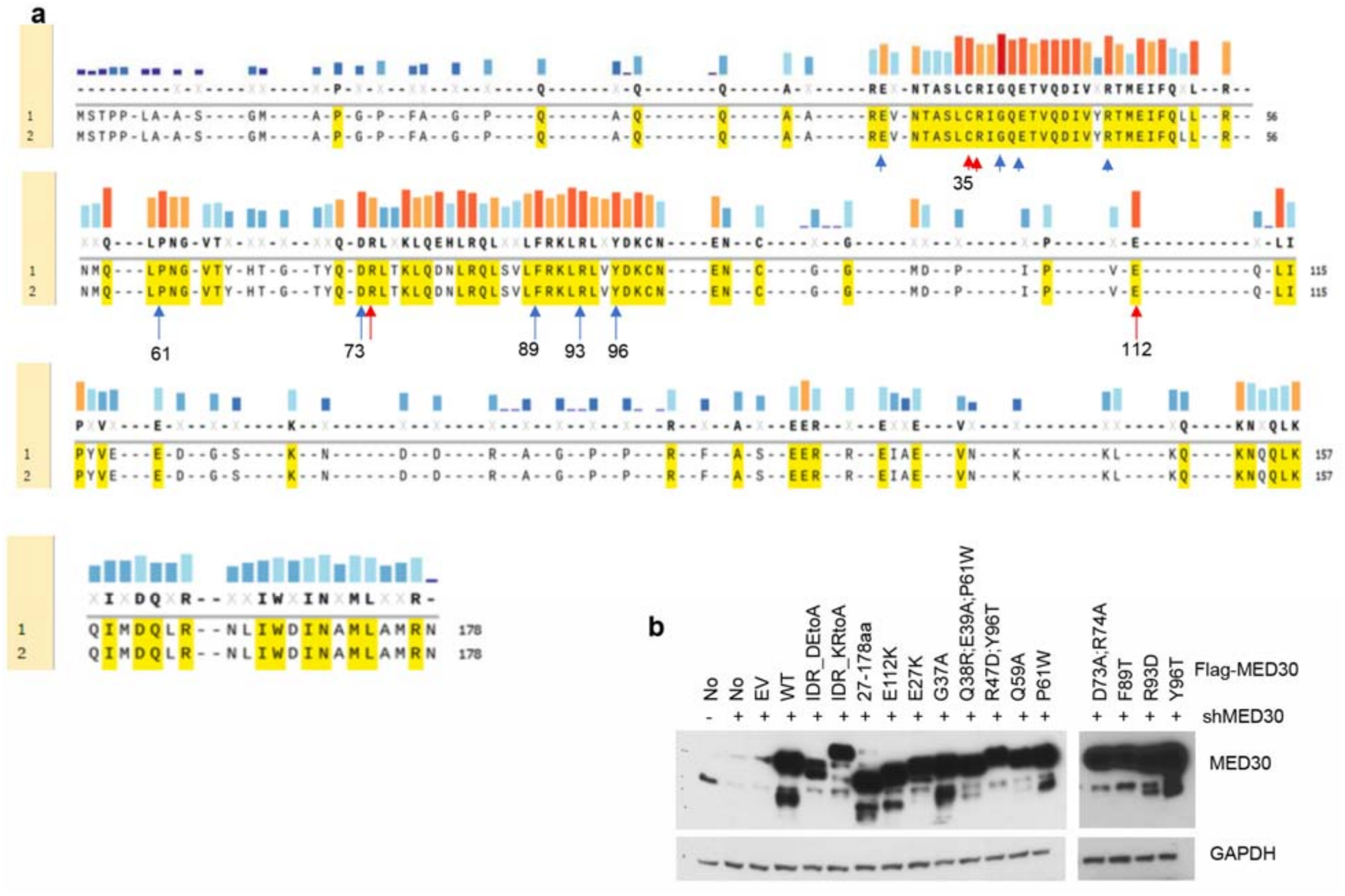
MED30 dominant-negative point mutation screen. a. MED30 sequence conservation analysis using the HmmerWeb server (https://www.ebi.ac.uk/Tools/hmmer/) by searching with 456 homologues. The first two lines were shown. b. Western blot to test MED30 mutations’ expression in 293T cells.

**Figure S4.**
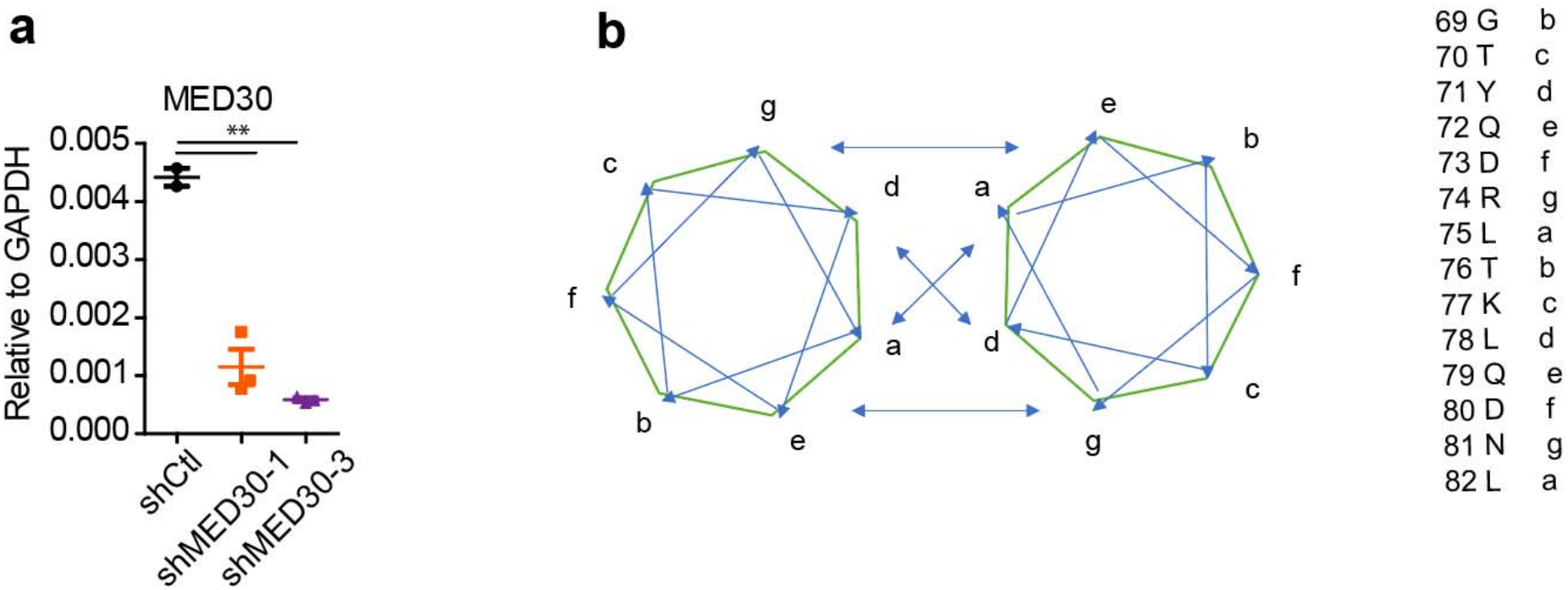
MED30 dominant-negative point mutation model. a. RT-qPCR to test shRNA knockdown efficacy in Dox-induced shMED30 Mia PaCa2 cells. b. Molecular graphics representation of a coiled-coil backbone secondary structure. The arrow within a heptagon indicates the amino acid connectivity.

